# Mitophagy promotes nuclear genome mutagenesis by fragmenting mitochondrial DNA

**DOI:** 10.64898/2026.12.21.775901

**Authors:** Jordan Fox, Xinhui Zhang, Yang Yu, Pilendra Thakre, Marenda A. Wilson, Lihua Sun, Kaifu Chen, Xin Wang, Weiwei Dang, Grzegorz Ira

## Abstract

Mitochondrial DNA (mtDNA) can integrate into nuclear genomes and contribute to cancer and genetic disorders. In fungi and humans, most nuclear mitochondrial DNA segments (NUMTs) are short (20–200 bp), but how these fragments arise remains unclear. In budding yeast, aging, starvation, and iron depletion increase NUMT formation. Aging and starvation stimulate mitophagy, the selective degradation of mitochondria, and we find that iron depletion does likewise. We therefore tested whether mitophagy promotes NUMT formation. Defects in mitophagy initiation, cargo engulfment, or vacuolar degradation nearly abolish NUMT formation. Mitophagy-induced mtDNA fragmentation requires the mitochondrial nuclease Nuc1, mitophagy proteins, vacuolar proteases, and the lipase Atg15. These findings suggest that breakdown of autophagic bodies within vacuoles enables Nuc1 to access and fragment mtDNA. Prolonged starvation reveals a mitophagy-independent pathway of NUMT formation in autophagy-deficient *atg1*Δ cells. Our findings reveal an unexpected mutagenic consequence of mitophagy, linking mitochondrial quality control to nuclear genome instability.

## Introduction

Mitochondrial DNA (mtDNA) fragments occasionally transfer to the nucleus and integrate into chromosomes, a process that is ongoing and widespread across eukaryotes. These insertions, termed nuclear mitochondrial DNA segments (NUMTs), are predominantly short, with median lengths of 60 bp in budding yeast and 156 bp in humans (*1, 2*). Most humans harbor approximately 1,000 NUMTs in their genomes, and de novo NUMT formation (numtogenesis) occurs at an estimated rate of one in every 10^4^ live births (*2*). Numtogenesis is significantly elevated in human cancers compared with the germline. NUMT integration can disrupt cancer-associated genes and contribute to oncogenic rearrangements, suggesting a potential role for numtogenesis in tumorigenesis (*2, 3*). NUMTs can also disrupt normal splicing or the production of full-length proteins, causing diverse genetic disorders (*4, 5*). Furthermore, a higher NUMT burden in the human prefrontal cortex has been associated with earlier mortality, suggesting a potential link between numtogenesis and aging (*6*). In mammals, several mechanisms of mtDNA release into the cytoplasm have been characterized in the context of innate immune signaling, apoptosis, and oxidative stress (reviewed in (*7, 8*)). Whether any of these mechanisms also contribute to the formation of stable chromosomal NUMTs remains unknown.

Once in the nucleus, mtDNA fragments can integrate into chromosomes during double-strand break (DSB) repair by non-homologous end joining (NHEJ). Studies in yeast and human cells have demonstrated mtDNA integration at DSBs induced by I-SceI, HO, or CRISPR–Cas9, with integration dependent on core NHEJ factors such as the Ku70–Ku80 heterodimer or DNA ligase IV (*9-12*). We previously demonstrated that, among DNA fragments ranging from 24 bp to 1 kb introduced into yeast cells, those approximately 60–150 bp long integrated most frequently at DSBs, suggesting that short DNA fragments are preferred substrates for NHEJ-mediated capture (*10*). Notably, this size range closely matches the typical lengths of naturally occurring NUMTs in yeast and humans. In yeast, large mtDNA fragments can also persist in the nucleus as unstable extrachromosomal circles ranging from <2 to >20 kb (*10, 13*). We refer to these circles as ecNUMTs (extrachromosomal circular NUMTs). Stable chromosomal integration of these molecules is rare (<1%), whereas most ecNUMTs are rapidly lost (*10*).

We previously showed that the mitochondrial nuclease Nuc1, the yeast homolog of endonuclease G (EndoG), has opposing effects on the formation of short chromosomal NUMTs and large ecNUMTs. NUMT formation increases by ∼2,000-fold during starvation, by at least 20-fold upon iron depletion, and by at least 50-fold following disruption of iron uptake and homeostasis in *aft1*Δ cells compared with growing wild-type cells (*10, 11*). Under all these conditions, NUMT formation depends almost entirely on Nuc1 (*10, 11*). Conversely, in *nuc1*Δ cells, mtDNA escapes degradation and enters the nucleus at an elevated frequency as long fragments that form unstable ecNUMTs (*10*). Recently, Cupo et al. demonstrated that the increased nuclear transfer of large unstable mtDNA molecules in *nuc1*Δ cells requires mitophagy (*14*). Whether mitophagy also promotes Nuc1-dependent mtDNA fragmentation and the formation of short, stable NUMTs in wild-type cells remains unknown.

Mitophagy is a selective form of autophagy that targets damaged or superfluous mitochondria for degradation in the vacuole (or lysosome in mammals). It shares the core machinery of bulk autophagy but requires selective recognition of mitochondrial cargo (reviewed in (*15, 16*); see also (*17*)). Two conditions that stimulate NUMT formation, starvation and iron depletion, also promote mitophagy in other fungi (*18, 19*). We therefore hypothesized that mitochondrial genome degradation during mitophagy generates short mtDNA fragments that serve as substrates for NUMT formation. Here, we show that both Nuc1-dependent mtDNA fragmentation and short NUMT formation require progression through mitophagy, including vacuolar degradation of mitochondrial cargo. We also identify a mitophagy-independent pathway of NUMT formation during prolonged starvation in *atg1*Δ cells deficient in general autophagy, but not in *atg32*Δ cells specifically deficient in mitophagy. Our findings reveal that mitochondrial genome degradation during organelle turnover can itself be mutagenic.

## Results

### Mitophagy results in NUMT formation

Starvation and iron depletion stimulate NUMT formation in budding yeast. While iron depletion was previously shown to induce mitophagy in *Candida glabrata* (*19*), whether it also promotes mitophagy in *Saccharomyces cerevisiae* remained unknown. We treated wild-type and *atg32*Δ cells lacking the mitophagy-specific receptor Atg32 with the ferrous iron chelator bathophenanthrolinedisulfonic acid (BPS) for 16 h. Mitophagy was monitored by fluorescence microscopy of the GFP-tagged mitochondrial matrix protein Idh1 delivered to vacuoles visualized by FM4-64 staining. Following BPS treatment, approximately 30% of wild-type cells exhibited vacuolar GFP fluorescence, compared with virtually no *atg32*Δ cells (**Figure 1A**). Similarly, approximately 33% of untreated *aft1*Δ cells defective in iron homeostasis exhibited vacuolar GFP fluorescence. Thus, iron dyshomeostasis promotes mitophagy in *S. cerevisiae*.

**Fig. 1.**
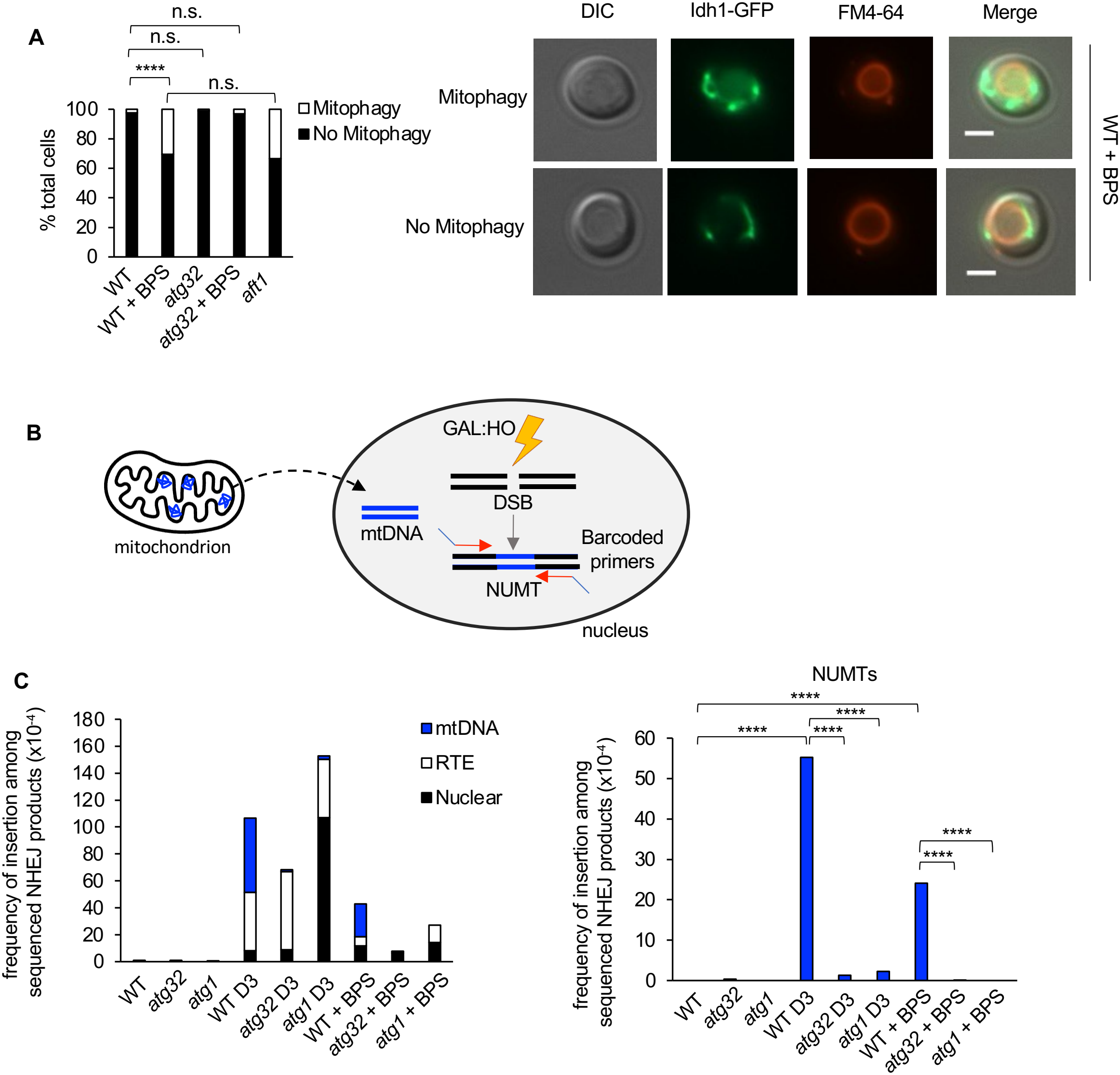
Mitophagy promotes NUMT formation during starvation and iron depletion. **(A)** Proportion of cells with active mitophagy measured by co-localization of Idh1-GFP with FM4-64 vacuolar staining with example images. Scale bars represent 2 µm. “+ BPS” indicates treatment with 250 µM BPS iron chelator for 16 h prior to imaging. n = 638, 500, 433, 483, and 386, respectively. P-values determined by two-tailed χ2 test with \*\*\*\**P* < 0.0001. **(B)** Schematic of *Break-Ins* method to detect NUMT templated insertions at double-strand breaks. **(C)** Frequency and types of inserted DNA at DSBs in mitophagy mutants. “+ BPS” indicates treatment with 250 µM BPS iron chelator for 16 h prior to plating on galactose. “D3” indicates cells were grown in stationary phase for three days in SC media prior to plating on galactose. P values were determined using two-tailed χ^2^ test with \*\*\*\**P* < 0.0001. n = number of independent NHEJ products tested and ranged from ∼50,000 to ∼150,000 and shown in **Table S3**. WT, WT D3, and a portion of reads from WT + BPS were previously published under GSE246469 and GSE277752. Exact read information available in **Table S4**.

We next assessed mtDNA integration at chromosomal DSBs using Break-Ins, a previously established amplicon sequencing method that allows simultaneous analysis of hundreds of thousands of independent DSB repair products (*10*). In this assay, a galactose-inducible HO endonuclease generates a single DSB at the *MAT****a*** locus on chromosome III. In the absence of homologous repair templates, survival under continuous HO induction depends primarily on imprecise NHEJ that alters the HO recognition site. Repair junctions are amplified and sequenced to determine the frequency, size, and genomic origin of inserted DNA fragments. Throughout this study, NUMT frequency is expressed as the proportion of recovered NHEJ products containing mtDNA insertions.

Here, we assessed the possible role of mitophagy in formation of NUMTs. As previously documented, we found that wild-type cells exhibited very frequent NUMTs after three days of starvation whereas no NUMTs were detected during growth in rich medium (**Figure 1C**). This increase in NUMT frequency was nearly entirely dependent on Atg32, a mitochondrial outer-membrane receptor for selective mitophagy. Similarly, cells treated with BPS showed increased NUMTs and this increase was also dependent on Atg32 (**Figure 1C**). We further tested NUMT formation in *atg1*Δ cells lacking the master autophagy-initiating kinase required to start autophagosome formation in yeast. Similarly, NUMT formation was reduced in *atg1*Δ cells following three days of starvation or iron depletion (**Figure 1C**).

### Nuc1 and mitophagy are epistatic with respect to NUMTs but not Ty cDNA insertions

We previously demonstrated that Nuc1 promotes NUMT formation while suppressing insertions of retrotransposon Ty cDNA during starvation (*10*). We therefore investigated whether both functions of Nuc1 depend on mitophagy. First, we established that Nuc1 is dispensable for mitochondrial delivery to vacuoles, as assessed by Idh1-GFP fluorescence following BPS treatment (**Figure 2A**). We next compared NUMT frequencies in *nuc1*Δ, *atg32*Δ, and *atg32*Δ *nuc1*Δ cells following three days of starvation or BPS treatment. The similarly low NUMT frequencies in both single mutants and the double mutant are consistent with Atg32 and Nuc1 acting in the same pathway to promote NUMT formation (**Figure 2B**). In contrast, deletion of *ATG32* had little effect on Ty cDNA insertions in either wild-type or *nuc1*Δ cells. Thus, Nuc1 promotes NUMT formation through a mitophagy-dependent mechanism while suppressing Ty cDNA insertions independently of mitophagy.

**Fig. 2.**
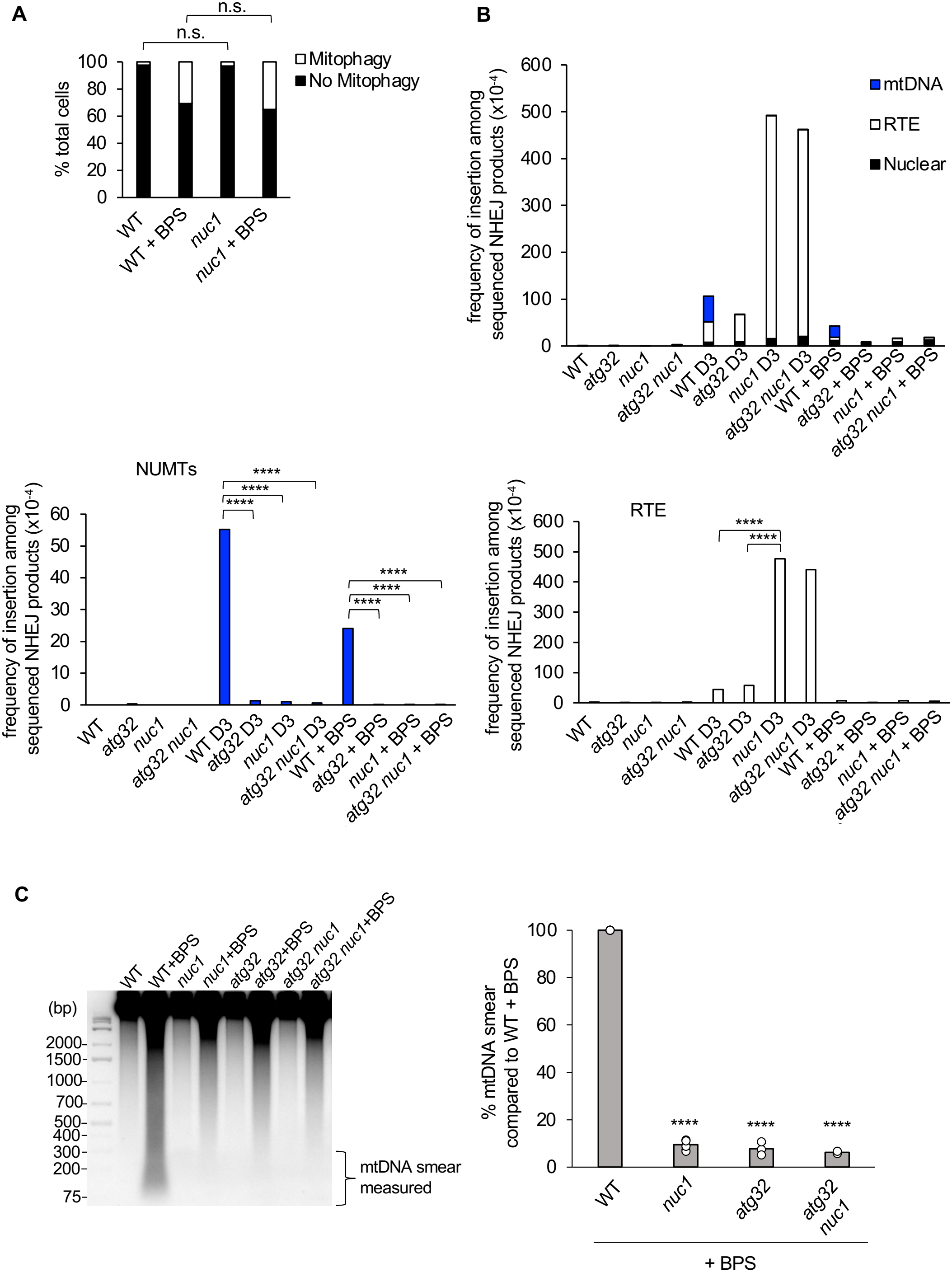
Atg32 and Nuc1 act in the same pathway to promote mtDNA fragmentation and NUMT formation. **(A)** Proportion of cells with active mitophagy measured by co-localization of Idh1-GFP with FM4-64 vacuolar staining. “+ BPS” indicates treatment with 250 µM BPS iron chelator for 16 h prior to imaging. n= 638, 500, 392, and 308, respectively. P-values determined by two-tailed χ^2^ test. **(B)** Frequency and types of inserted DNA at DSBs in mitophagy mutants. “+ BPS” indicates treatment with 250 µM BPS iron chelator for 16 h prior to plating on galactose. “D3” indicates cells were grown in stationary phase for three days in SC media prior to plating on galactose. P values were determined using two-tailed χ^2^ test with \*\*\*\**P* < 0.0001. n = number of independent NHEJ products tested and ranged from ∼50,000 to ∼150,000 and shown in **Table S3**. WT, *nuc1*, WT D3, *nuc1* D3, and a portion of reads from WT + BPS were previously published under GSE246469 and GSE277752. Exact read information available in **Table S4**. **(C)** Southern blot analysis and quantification of mtDNA smear in wild type and mitophagy mutants. “+ BPS” indicates treatment with 250 µM BPS iron chelator for 16 h prior to DNA extraction. P values are compared to wild type treated with BPS (mean ± SD; n = 5, 4, 3, and 3 biological replicates respectively) and were determined using two-tailed ordinary one-way ANOVA with \*\*\*\**P* < 0.0001.

### Mitophagy is required for Nuc1-dependent mtDNA fragmentation during iron depletion

Previously, we demonstrated that mtDNA is degraded in response to starvation and this degradation depends on Nuc1 (*10*). To understand whether mtDNA is also degraded in response to iron depletion and whether Nuc1 is necessary for this degradation, whole-cell DNA extracts were separated by gel electrophoresis and analyzed via Southern blot with a mtDNA-specific probe to identify small mtDNA fragments of ∼300 bp or less. Wild-type cells exhibited a strong smear of small mtDNA fragments upon BPS treatment, and this degradation was absent in *nuc1*Δ cells. Furthermore, blocking mitophagy in *atg32*Δ cells similarly eliminated the mtDNA smear after BPS treatment, and a similar phenotype was observed in *atg32*Δ *nuc1*Δ double mutant (**Figure 2C**). Together, these data indicate that during iron deprivation, mitophagy is necessary for Nuc1-mediated degradation of mtDNA.

### All major steps of mitophagy are needed for NUMT formation during iron deprivation

To determine which stages of mitophagy are required for NUMT formation, we examined mutants affecting mitochondrial recognition, mitophagosome formation and maturation, and vacuolar degradation of mitochondrial cargo (**Figure 3A**). Upon mitophagy induction, the mitochondrial outer membrane receptor Atg32 recruits the scaffold protein Atg11 and the core autophagy machinery, including Atg1 (reviewed in (*16*)). Mitochondrial fission during cargo engulfment is facilitated by the dynamin-related GTPase Dnm1 and the intermembrane-space protein Atg44/mitofissin (*20-22*). While Atg44 is essential for efficient mitophagy, loss of Dnm1 only partially impairs this process (*20, 23*). Ymr1 promotes mitophagosome maturation and subsequent fusion with the vacuole by dephosphorylating PI3P (*24*), although its loss causes only a partial mitophagy defect (*20, 25*). Following fusion, autophagic bodies containing mitochondrial cargo are released into the vacuolar lumen and degraded by the phospholipase Atg15 and vacuolar hydrolases (*26*). We also examined *ppg1*Δ cells, in which loss of Ppg1-mediated inhibitory dephosphorylation of Atg32 enhances mitophagy (*27*).

**Fig. 3.**
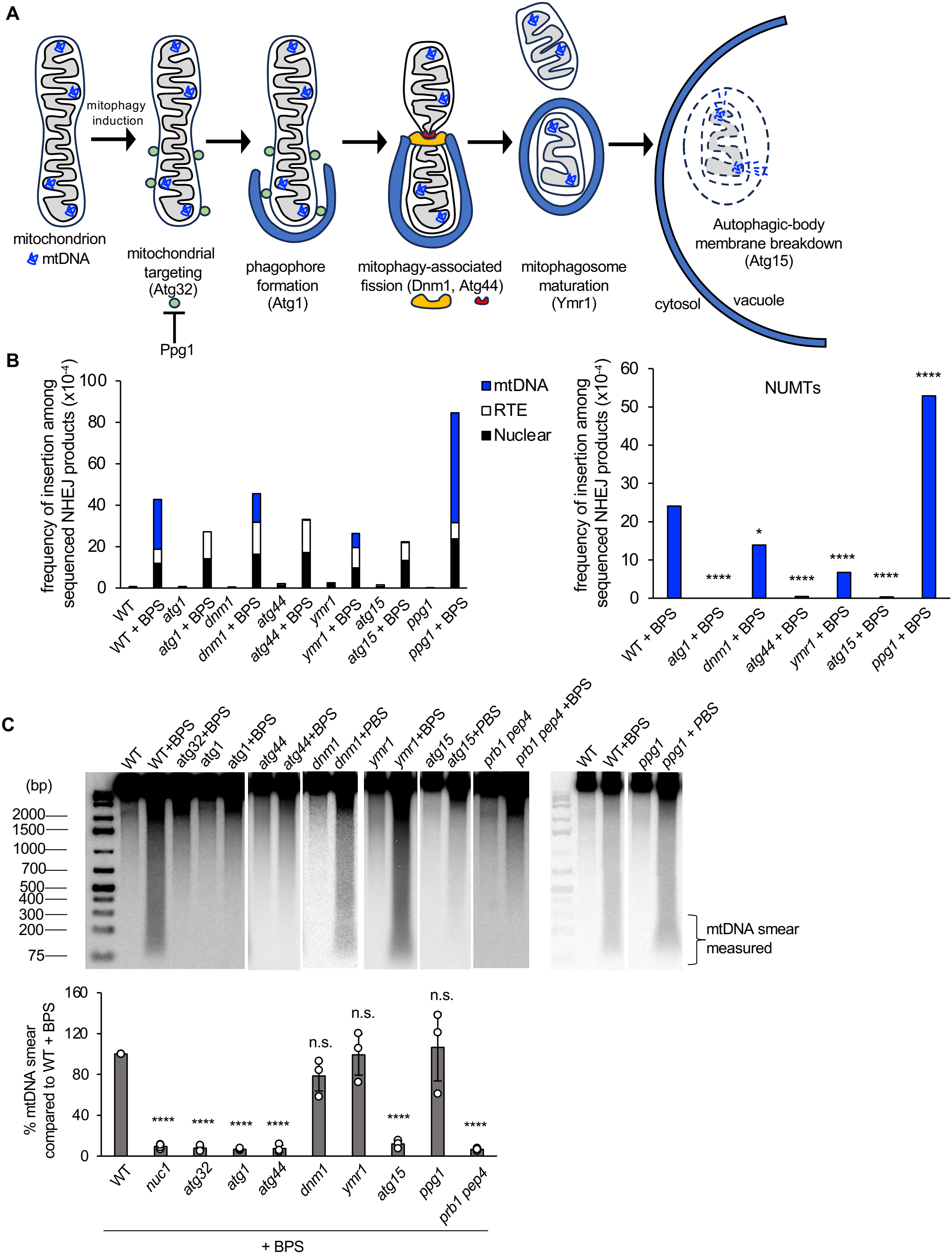
Vacuolar degradation of mitochondrial cargo is required for mtDNA fragmentation and NUMT formation. **(A)** Scheme showing selected mitophagy proteins examined in this study indicated at their associated steps. **(B)** Frequency and types of inserted DNA at DSBs in mitophagy mutants. “+ BPS” indicates treatment with 250 µM BPS iron chelator for 16 h prior to plating on galactose. P values compared to wild type + BPS were determined using two-tailed χ^2^ test with \**P* < 0.05 and \*\*\*\**P* < 0.0001. n = number of independent NHEJ products tested and ranged from ∼50,000 to ∼150,000 and shown in **Table S3**. WT, *dnm1*, and a portion of reads from WT + BPS were previously published under GSE246469 and GSE277752. Exact read information available in **Table S4**. **(C)** Southern blot analysis and quantification of mtDNA smear in wild type and mitophagy mutants. “+ BPS” indicates treatment with 250 µM BPS iron chelator for 16 h prior to DNA extraction. P values are compared to wild type treated with BPS (mean ± SD; n = 3 for all strains except wild type [n = 5] and *nuc1*Δ [n=4]) and were determined using two-tailed ordinary one-way ANOVA with \*\*\*\**P* < 0.0001.

Following BPS treatment, NUMT formation was nearly abolished in *atg44*Δ cells, similar to *atg32*Δ and *atg1*Δ cells. In contrast, NUMT frequency was reduced approximately twofold in *dnm1*Δ cells and 3.5-fold in *ymr1*Δ cells, both of which retain partial mitophagy activity (**Figure 3B**). We confirmed that mitochondrial delivery to vacuoles persisted in *ymr1*Δ cells (**Figure S1**). Strikingly, NUMT formation was nearly abolished in *atg15*Δ cells despite the accumulation of mitochondrial cargo within vacuoles (**Figure 3B and Figure S1**). Finally, *ppg1*Δ cells, which exhibit enhanced mitophagy, showed an approximately twofold increase in NUMT frequency. The persistence of other classes of DNA insertions in mitophagy-defective mutants (Figures 2B and 3B) argues against a general defect in DNA fragment capture during NHEJ and supports a specific reduction in the availability of mtDNA substrates.Together, these findings demonstrate that efficient NUMT formation requires progression through mitophagy, including the final step of autophagic body degradation within vacuoles.

### Vacuolar degradation of autophagic bodies is required for mtDNA fragmentation

We next examined whether defects at successive stages of mitophagy affect mtDNA fragmentation during iron depletion. Similar to *atg32*Δ and *atg1*Δ cells, *atg44*Δ and *atg15*Δ cells exhibited little detectable mtDNA fragmentation following BPS treatment. Although NUMT frequencies were reduced in *dnm1*Δ and *ymr1*Δ cells and increased in *ppg1*Δ cells, the abundance of short mtDNA fragments in these mutants did not differ significantly from that in wild-type cells (**Figure 3C**). We also tested a double mutant of *pep4*Δ *prb1*Δ for mtDNA degradation. Pep4 and Prb1 are required for activation of Atg15’s lipase function (*26*). As expected, the *pep4*Δ *prb1*Δ double mutant phenocopied *atg15*Δ with respect to mtDNA degradation, exhibiting no smeared mtDNA after mitophagy induction by BPS treatment (**Figure 3C**). Together, these findings strongly suggest that vacuolar degradation of mitochondrial cargo enables Nuc1 to access and fragment mtDNA, generating substrates for NUMT formation.

### Mitophagy-independent NUMT formation occurs during late stationary phase

When we analyzed the role of Nuc1 and starvation-induced mitophagy in NUMT formation, we starved cells for three days. Previous work established that general autophagy, but not mitophagy, is needed for maintenance of mtDNA during prolonged starvation (e.g. (*28*)). Here, we extended the time of starvation to eight days and re-examined the role of autophagy and mitophagy in NUMT formation. We confirmed here that by three days of starvation most of the wild-type, *atg32*Δ, and *atg1*Δ cells retain respiration and therefore mtDNA, while at eight days of starvation, *atg1*Δ cells become respiration deficient at higher frequency compared to wild-type or *atg32*Δ (**Figure 4A**). When the mitophagy-defective mutant *atg1*Δ is grown in stationary phase for three days, NUMT integrations are largely abolished, similar to *atg32*Δ cells (**Figure 4B**). However, after eight days of growth, NUMT levels are further induced in *atg1*Δ but not in *atg32*Δ (**Figure 4B**), indicating the existence of a mitophagy-independent pathway of mtDNA degradation and transfer to the nucleus in late stationary phase. We compared NUMT insertions in wild-type and *atg1*Δ cells aged for three or eight days and found that the distribution of inserted mtDNA was comparable (**Figure 4C**), while the size of NUMTs significantly increased in *atg1*Δ cells at eight days, suggesting distinct pattern of mtDNA degradation (**Figure 4D**). Together, these findings reveal a mitophagy-independent route of NUMT formation that becomes prominent during prolonged starvation in autophagy-deficient cells.

**Fig. 4.**
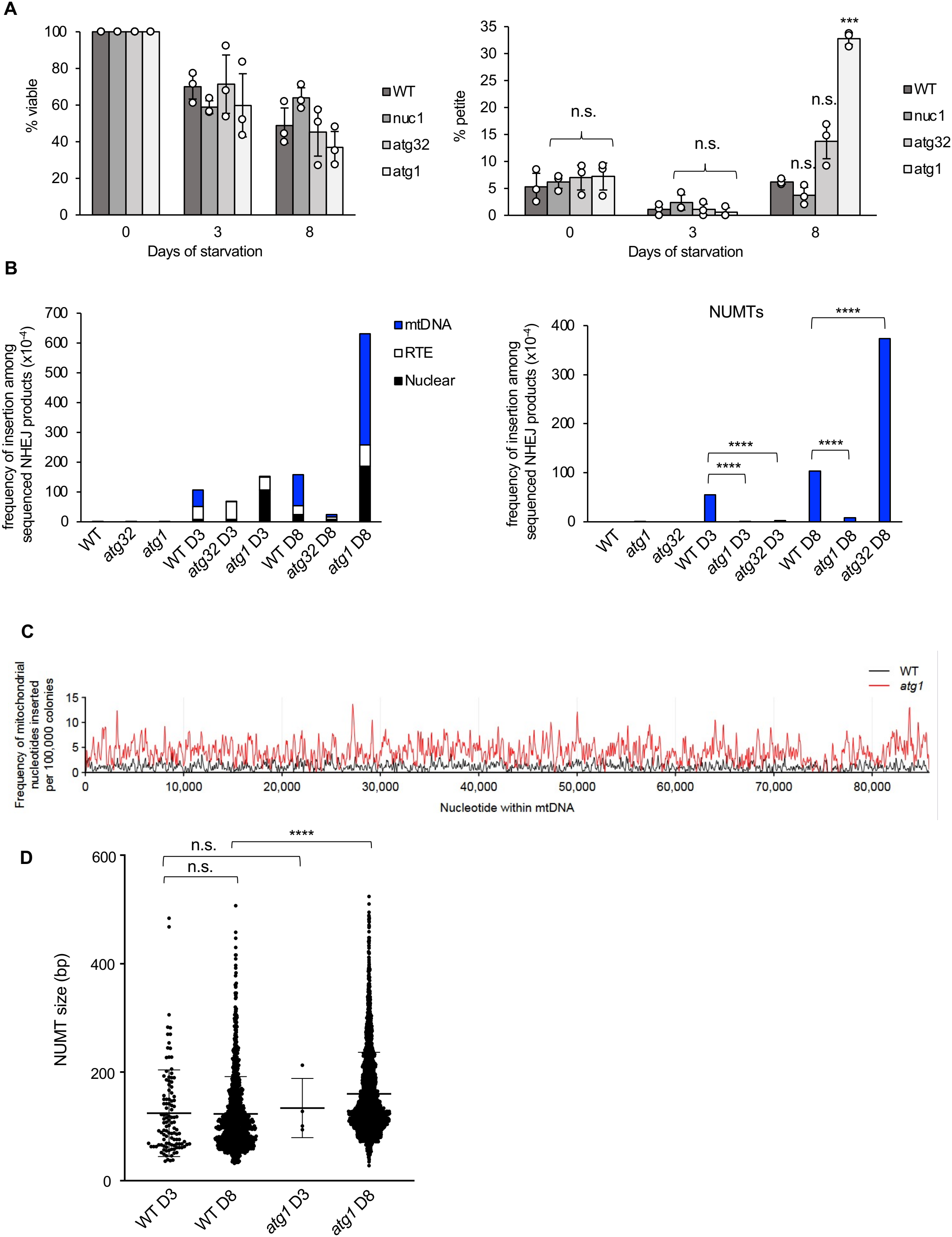
General autophagy suppresses NUMTs during prolonged starvation. **(A)** Percentage of viable cells and petite cells in wild type and mitophagy mutants after three or eight days of starvation. Mean ± SD, n = 3 biological replicates per strain. P values are compared to wild type for each group and were determined using two-tailed two-way repeated measures ANOVA with \*\*\**P* < 0.001. **(B)** Frequency and types of inserted DNA at DSBs in wild type, *atg32*Δ, or *atg1*Δ mutant. “D3” and “D8” indicate cells were grown in stationary phase for three or eight days in SC media prior to plating on galactose. P values were determined using two-tailed χ^2^ test with \*\*\*\**P* < 0.0001. n = number of independent NHEJ products tested and ranged from ∼50,000 to ∼150,000 and shown in **Table S3**. WT, WT D3, and WT D8 were previously published under GSE246469. Exact read information available in **Table S4**. **(C)** Analysis of mtDNA sequences inserted at DSB in wild-type and *atg1*Δ cells after 8 days of starvation. **(D)** Average NUMT size in wild type or *atg1*Δ mutant. “D3” and “D8” indicate cells were grown in stationary phase for three or eight days in SC media prior to plating on galactose. Mean± SD, n = 112, 1121, 4, and 2920 NUMTs respectively. P values were determined using two-tailed ordinary one-way ANOVA with \*\*\*\**P* < 0.0001.

## Discussion

The transfer of mtDNA to the nucleus and its integration into the nuclear genome are widespread among eukaryotes, yet the mechanisms underlying these processes remain largely unknown (review in (*29, 30*)). We previously demonstrated that starvation and iron depletion promote NUMT formation in a Nuc1-dependent manner (*10, 11*). However, how these conditions promote Nuc1-mediated mtDNA degradation has remained unresolved. Here, we identify mitophagy as the pathway linking these conditions to mtDNA fragmentation and the formation of short NUMTs in wild-type budding yeast. Both starvation and iron depletion induced mitophagy, with iron depletion representing a previously unrecognized trigger in budding yeast. Specifically, the iron chelator BPS induced Atg32-dependent mitophagy, while both mitophagy and numtogenesis occurred spontaneously in *aft1*Δ cells with impaired iron homeostasis. These findings extend previous observations of iron depletion-induced mitophagy in the fungus *Candida glabrata* (*19*) and in mammalian cells (*31, 32*). Loss of the upstream mitophagy receptor Atg32 nearly abolished mtDNA integration at nuclear DNA breaks during starvation or iron depletion, supporting a key role for mitophagy in NUMT formation under these conditions. Furthermore, *ATG32* and *NUC1* are genetically epistatic with respect to numtogenesis, consistent with their participation in the same pathway, while Nuc1 is dispensable for mitophagy itself.

Our analysis of successive steps in mitophagy showed that NUMT formation requires progression through the pathway, from Atg32-mediated mitochondrial targeting through phagophore formation, mitophagy-associated mitochondrial fission, delivery to the vacuole, and breakdown of autophagic bodies within the vacuole. NUMT frequency closely paralleled the reported effects of individual mutations on mitophagy. Partial impairment of mitophagy in *dnm1*Δ and *ymr1*Δ cells was accompanied by reduced NUMT formation, whereas enhanced mitophagy in *ppg1*Δ cells was associated with increased NUMT formation. Southern blot analysis further revealed that mtDNA fragmentation was nearly abolished in all mutants that block mitophagy or prevent vacuolar cargo degradation (*atg32*Δ, *atg1*Δ, *atg44*Δ, *atg15*Δ, and *pep4*Δ *prb1*Δ). In contrast, mtDNA fragmentation in mutants with partially impaired (*dnm1*Δ, *ymr1*Δ) or enhanced (*ppg1*Δ) mitophagy did not differ significantly from that in wild-type cells. This may reflect the fact that steady-state levels of mtDNA fragments detected by Southern blotting depend on both their generation and subsequent degradation. The requirement for Atg15 in Nuc1-dependent mtDNA fragmentation suggests that autophagic body breakdown enables Nuc1 to access mtDNA within the vacuole. No vacuolar DNA nuclease has been identified in *S. cerevisiae*, raising the possibility that Nuc1 supplies an important source of nuclease activity following mitophagic delivery. Together, these findings support a model in which mitophagy delivers mitochondria to the vacuole, where breakdown of autophagic bodies enables Nuc1 to access and fragment mtDNA. Some of the resulting fragments subsequently reach the nucleus and integrate into chromosomal DNA at double-strand breaks **(Figure 5)**.

**Fig. 5.**
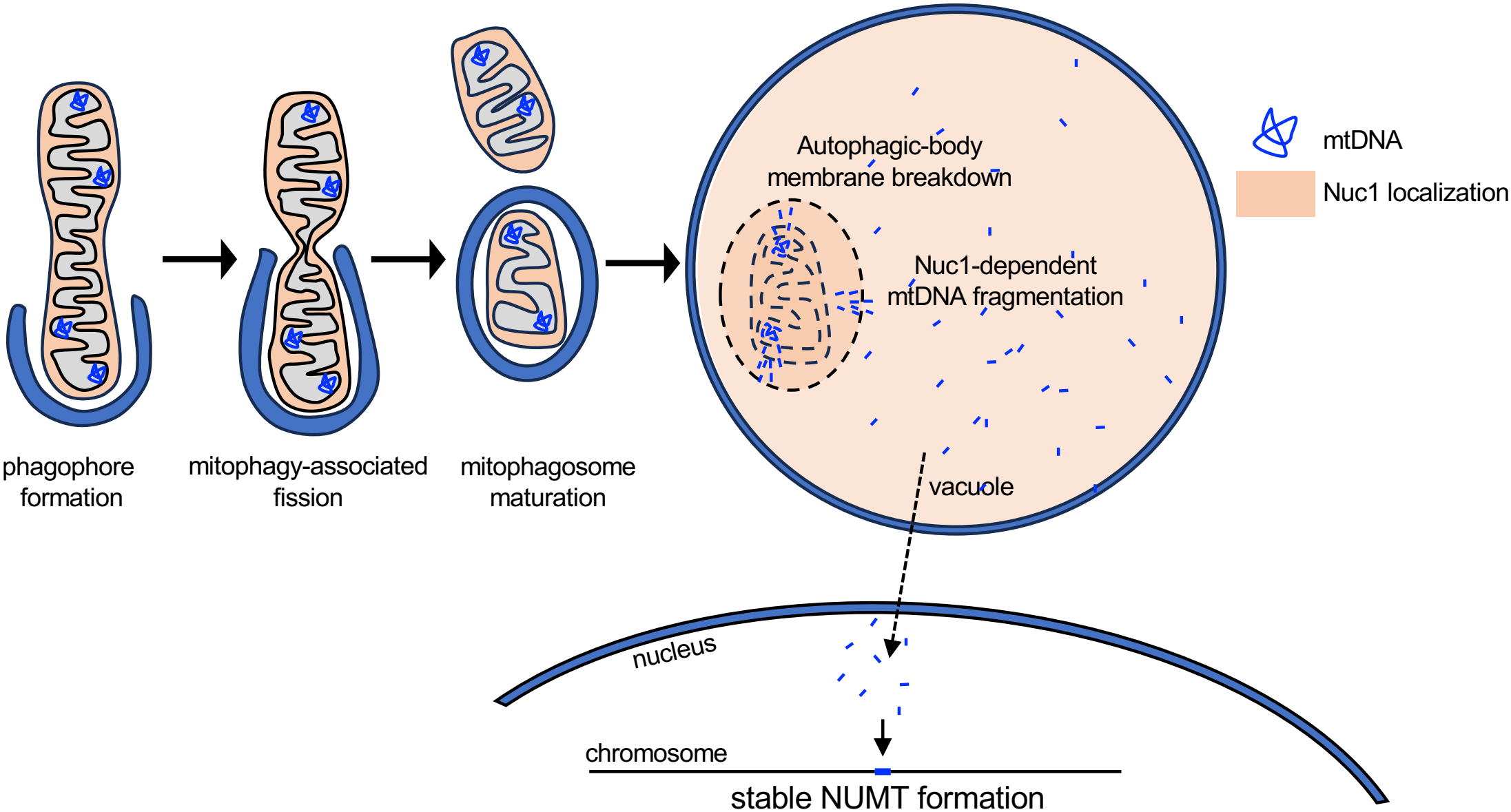
Proposed model of mitophagy-induced NUMT formation. Mitophagy delivers mitochondria to the vacuole, where Nuc1 gains access to mtDNA and degrades it into short fragments. Some of these fragments reach the nucleus and occasionally integrate into the nuclear genome, giving rise to NUMTs.

We previously found that the formation of nearly all stable NUMTs is abolished in *nuc1*Δ cells during starvation or following BPS treatment. Nevertheless, mtDNA transfer to the nucleus still occurs at an elevated frequency in these cells, but in a different form: much larger DNA fragments that form unstable circular ecNUMTs (*10, 11*). These discoveries were made in an assay that detects nuclear transfer of mtDNA fragments retaining an intact *TRP1* reporter and an associated replication origin in a form of circular DNA. Their maintenance may depend on mitochondrial sequences capable of functioning as origins of nuclear DNA replication, allowing circular molecules to replicate and persist (*33, 34*). A recent study from the Youle laboratory demonstrated that the increased transfer of these large unstable mtDNA in *nuc1*Δ cells also requires mitophagy and vacuolar degradation of autophagic bodies, implicating the vacuole as an intermediate in mtDNA transfer to the nucleus (*14*). Our study examines a distinct outcome: the formation of short, stable NUMTs through insertion into chromosomal double-strand breaks (DSBs) in wild-type cells. In contrast to long ecNUMTs that form at a high frequency in *nuc1*Δ cells, these stable NUMTs are the result of Nuc1 activity. We note that short NUMTs are common across eukaryotes, while large, unstable ecNUMTs have not yet been studied outside of yeast. Our analysis of mtDNA fragmentation provides a mechanistic link between mitophagy and stable NUMT formation. Together with the findings of Cupo and colleagues (*14*), our results suggest that mitophagy provides a common route for mitochondrial DNA transfer to the nucleus, while Nuc1-dependent processing influences the size and ultimate fate of the transferred DNA. Thus, Nuc1 suppresses the nuclear transfer of large mtDNA molecules while promoting the formation of short, stable chromosomal NUMTs.

How mtDNA fragments generated during vacuolar degradation reach the nucleus remains unknown. Cells expressing predominantly cytosolic Nuc1-ΔN, which lacks a mitochondrial targeting signal, were recently shown to transfer long, unstable ecNUMTs at a comparable level to *nuc1*Δ cells, suggesting that mtDNA reaches the nucleus without exposure to the bulk cytosol (*14*). However, another recent study demonstrated that cytosolic Nuc1 is highly unstable and inhibited by another protein called Nic1, indicating that a cytosolic route of mtDNA from vacuoles to nucleus cannot be excluded (*35*). Nuc1 also suppresses genomic insertions of retrotransposon Ty cDNA in aging cells, consistent with degradation of incomplete cDNA intermediates (*10*). Because Ty reverse transcription occurs in cytoplasmic virus-like particles, this suppression may reflect residual cytosolic Nuc1 activity against cDNA intermediates or their RNA templates. Alternatively, Nuc1 could indirectly limit Ty cDNA production through the recently proposed Nuc1-dependent mitochondrial RNA surveillance system (*35*).

Mitophagy is not the only pathway contributing to NUMT formation in yeast. During prolonged starvation, autophagy-deficient cells exhibited increased respiratory deficiency accompanied by a marked increase in NUMT formation. These NUMTs were longer, suggesting less extensive mtDNA processing before integration. These findings suggest an additional route of mtDNA degradation and nuclear transfer when autophagy is impaired. The site of mtDNA degradation and the mechanism of transfer under these conditions remain to be established.

The properties of natural NUMTs raise the possibility that the pathway identified here contributes to numtogenesis beyond the experimental conditions examined in this study. In *S. cerevisiae*, the 32 identified NUMTs have a median length of approximately 60 bp, with similarly short size distributions observed in *K. lactis, D. hansenii, Y. lipolytica*, and other fungi (*1*). These sequences originate from diverse regions of the mitochondrial genome without obvious donor hotspots, resembling the NUMTs described here. Short NUMTs also predominate in humans: 63.2% were shorter than 200 bp, with a median length of 156 bp (*2*). These similarities are consistent with the integration of short fragments generated during mtDNA degradation. Our previous work demonstrated that DNA fragments introduced by transformation and ranging from 60 to 150 bp integrate more efficiently at induced DSBs through NHEJ than longer fragments (*10*), supporting preferential integration as a contributor to the size distribution of NUMTs. The present study identifies Nuc1-mediated mtDNA degradation during mitophagy as a source of such short integration substrates in yeast. Thus, two complementary mechanisms may contribute to the predominance of short NUMTs in eukaryotic genomes. Mitochondrial genome degradation generates short DNA fragments, while NHEJ preferentially captures fragments within this size range.

Whether a comparable pathway contributes to NUMT formation in humans remains to be established. Recently, human ENDOG, EXOG, and REXO2 were shown to constitute a mitochondrial intermembrane space nuclease barrier that restricts nucleic acid escape into the cytoplasm (*36*). Interestingly, purified ENDOG preferentially fragments long DNA molecules *in vitro*, generating shorter intermediates that appear comparable in size to the NUMTs observed here. These fragments are further degraded by EXOG and REXO2. Mammalian lysosomes also employ a stepwise mechanism of DNA degradation involving DNase II and PLD3 (reviewed in (*37*)). Both enzymes have been implicated in lysosomal mtDNA clearance during mitochondrial turnover, limiting DNA accumulation and inflammatory signaling (*38, 39*). Our work in yeast suggests that incomplete clearance could leave mtDNA fragments available for transfer to the nucleus and integration into nuclear DNA. Notably, DNase II downregulation has been reported in senescent cells (*40*), and NUMTs accumulate during replicative aging of human fibroblasts (*6*). Whether impaired lysosomal mtDNA degradation contributes to this accumulation remains to be determined.

In summary, our findings reveal that mitochondrial genome degradation during mitophagy can itself be mutagenic by generating short DNA fragments that become permanently incorporated into nuclear chromosomes. The stimulation of this process by starvation and iron depletion provides a direct link between environmental stress, mitochondrial turnover, and nuclear genome variation. Thus, a conserved pathway of organelle quality control can also contribute to genome diversification.

## Materials and Methods

### Yeast strains

All yeast strains used to analyze insertions at HO-induced DSBs and degraded mtDNA derive from the JKM139 strain, a gift from James Haber. All strains used to analyze mitophagy via fluorescence microscopy of GFP-tagged Idh1 derive from BY4741. All strains are listed in **Table S1**.

### Yeast growth, media, and DSB induction

Cells were grown to saturation overnight in YEPD (1% yeast extract, 2% peptone, 2% dextrose), washed twice with YEP-Raffinose (1% yeast extract, 2% peptone, 2% raffinose), and inoculated in 12 mL YEP-Raffinose overnight to a final density of 2×10^7^ cells/mL. To induce HO-mediated DSBs, 500 µL culture was plated onto at least six 150×15mm YEP-Gal plates (1% yeast extract, 2% peptone, 2.5% agar, 2% galactose) per strain. For stationary phase, cells were grown to saturation overnight in SC media (1.72 g/L yeast nitrogen base without amino acids [USBiological, Y2030], 2 g/L amino acid mix [Bufferad, S0051], 0.5% ammonium sulfate, 2% dextrose). The cultures were diluted to an OD_600_ of 0.1 in 50 mL fresh SC in 250 mL flasks. Cells were incubated with shaking for 3 days and plated on YEP-Gal plates to induce HO. Additionally, for all experiments ∼100 cells were plated on YEPD plates and replica plated to glycerol plates (1% yeast extract, 2% peptone, 2% glycerol) to determine the proportion of respiration competent cells. BPS was added to a final concentration of 250 µM for 16 h iron chelation treatment as indicated. Incubations were carried out at 30°C. Colonies from all YEP-Gal plates were collected after 5-7 days of incubation to analyze NHEJ repair products.

### Library preparation and *Break-Ins* analysis

Library preparation was carried out as previously described for *Break-Ins* analysis. Briefly, colonies collected from YEP-Gal plates were counted and pooled for each strain. Genomic DNA was extracted from ∼100 µL cell pellet per sample using a standard glass beads and phenol/chloroform extraction method. DNA was treated with 0.1 mg/mL RNase A overnight and normalized to 10 ng/ µL in water. Illumina amplicon sequencing protocol 15044223 Rev. B was adapted for library preparation. A high-fidelity polymerase (KAPA HiFi HotStart ReadyMix, Roche, 7958927001) was used to amplify the *MAT****a*** locus with homemade barcoded primers to prevent index hopping (sequences provided in **Table S2**), then to add barcoded Illumina primers (Nextera XT V2 Index, Illumina FC-131-2001). Bead cleanup was performed after each round of PCR with AMPure XP beads (Beckman Coulter, A63880). The average size of DNA was determined by TapeStation and barcoded samples were normalized to 4 nM and pooled in a final combined library. Sequencing was performed with PhiX library (Illumina, FC-110-3001) on the Illumina MiSeq platform with MiSeq Reagent Kit v3 (600 cycle) (Illumina, MS-102-3003).

### Fluorescence microscopy

A BX51 fluorescence microscope (Olympus) equipped with an Axiocam 506 monochromatic camera (Carl Zeiss) and 100X oil immersion objective was used to acquire images. Images were acquired and processed with ZEN software (Carl Zeiss). To visualize vacuoles, log phase cells were stained with 16 µM FM4-64 (BioTracker 640 Red C2 [FM4-64] Synaptic Dye, Millipore, SCT127) for 20 minutes. Cells were then grown in dye-free media for an additional 90 minutes before resuspending in 1 X PBS for visualization. For *aft1*Δ, cells were grown on glycerol plates prior to inoculation in YPD to ensure the initial presence of mtDNA. Mitochondria were stained with 500 nM MitoTracker Red CMXRos (Cell Signaling Technology, 9082S) as indicated.

### Southern blot analysis of undigested DNA

For analyses of mtDNA, yeast cultures were grown as described above in raffinose media with 250 µM BPS treatment for 16 h where indicated before harvesting by centrifugation. For all samples, genomic DNA was extracted by resuspending cell pellets in 500 µL extraction buffer (1% SDS, 100 mM NaCl, 50 mM Tris-HCl pH 8.0, 10 mM EDTA) and adding 5 µL β-mercaptoethanol and 10 µL 100 T Zymolase (10 mg/mL) (MP Biomedicals, 320931). Cells were lysed with shaking for 30-90 minutes at 30°C. DNA was then extracted using standard phenol/chloroform extraction and digested overnight with RNaseA (0.1 mg/mL) at 37°C. Undigested DNA was run on a 1.5% agarose gel for 3 hours at 100V and subjected to Southern blot analysis using a mtDNA specific DNA probe amplified by primers mtDNA-F1 and mtDNA-R2 (sequences provided in **Table S2**). Southern blot analysis was done as previously described (*10*) and quantification of mtDNA smear was done using ImageQuant TL10.2 software (Cytiva). The pixel intensity of the mtDNA smear in mutants was compared to wild-type cells.

### Data availability

Sequencing data generated in this study have been deposited in the NCBI SRA under BioProject PRJNA1580957. Previously published data reanalyzed in this study are available under GEO accession GSE246469/ SRA BioProject PRJNA1033160 (*10*) and GSE277752/ SRA BioProject PRJNA1163882 (*11*). Details on reanalyzed data are included in **Table S4**.

### Code availability

The Break-Ins analysis workflow used in this study was adapted from code previously published by Yu et al. (2024). The integrated workflow and scripts are available at https://github.com/temoc22/iDSBins2026. Additional information needed to reproduce the analyses is available from the corresponding authors upon request.

### Statistical analysis

Statistical analyses were conducted using GraphPad Prism 11 software. Comparisons for fluorescence microscopy analysis of mitophagy were conducted using two-tailed χ2 test. Analyses of inserted DNA via *Break-Ins* were conducted using two-tailed χ2 test. Quantifications of Southern blot analyses of mtDNA smear signals were assessed using two-tailed ordinary one-way ANOVA. The percentage of petite cells after starvation were compared using two-tailed two-way repeated measures ANOVA. NUMT size comparisons were conducted using two-tailed one-way ordinary ANOVA.

## Abbreviations

BPS: bathophenanthrolinedisulfonic acid
DSB: double-strand break
ecNUMTs: extrachromosomal circular nuclear mitochondrial DNA segments
GEO: gene expression omnibus
IMM: inner mitochondrial membrane
mtDNA: mitochondrial DNA
NHEJ: non-homologous end joining
NUMT: nuclear mitochondrial DNA segments
OMM: outer mitochondrial membrane
WT: wild type

## Funding

National Institutes of Health grant R35GM158251 (G.I.)

National Institutes of Health grant R01GM138407 (K.C.)

National Institutes of Health grant R01AG074540 (W.D.)

National Institutes of Health grant R01AG081347 (W.D.)

National Institutes of Health grant 5T32GM007526-48 (J.F.)

## Author contributions

Conceptualization: J.F., G.I., Y.Y., X.Z.

Methodology: J.F., Y.Y., X.Z., X.W., K.C., G.I.

Investigation: J.F., Y.Y., X.Z., X.W., G.I., L.S., P.T., M.A.W.

Visualization: J.F., Y.Y., X.Z.

Supervision: G.I., W.D.

Writing—original draft: J.F., G.I.

Writing—review & editing: J.F., G.I.

## Competing Interests

The authors declare they have no competing interests.

## Declaration of generative AI use

The authors used ChatGPT (OpenAI, Astra 6.0) to refine the manuscript’s language, clarity, and identify relevant literature. The authors reviewed all revisions, verified the originality and accuracy of the content and references, confirmed compliance with the tool’s terms of use, and assume full responsibility for the manuscript.

## Supplemental Figure Legends

**Fig. S1.**
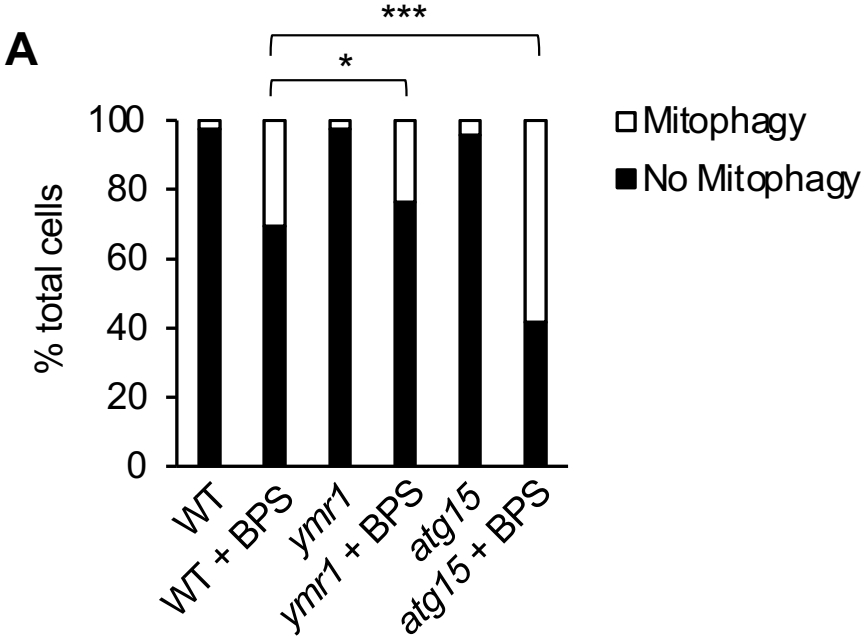
Loss of Ymr1 causes partial mitophagy defect. **(A)** Proportion of cells with active mitophagy measured by co-localization of Idh1-GFP with FM4-64 vacuolar staining. “+ BPS” indicates treatment with 250 µM BPS iron chelator for 16 h prior to imaging. n = 638, 500, 345, 469, 369, and 338, respectively. P-values determined by two-tailed χ2 test with \**P* < 0.05, and \*\*\**P* <0.001.

## Notes

### Competing Interest Statement

The authors have declared no competing interest.

