## Supplementary Information for "Mitophagy promotes nuclear genome mutagenesis by fragmenting mitochondrial DNA"

**Table S1**. List of yeast strains used in this study

| Strain name | Parental Strain | Genotype | Source |
|---|---|---|---|
| **Strains for Break-Ins insertion analysis and Southern blot analysis** | | | |
| JKM139 | | DELho hml::ADE1 MATa hmr::ADE1 ade1 leu2-3,112 lys5 trp1::hisG ura3-52 ade3::GAL10::HO | (*1*) |
| JKM179 | | DELho hml::ADE1 MATα hmr::ADE1 ade1 leu2-3,112 lys5 trp1::hisG ura3-52 ade3::GAL10::HO | (*1*) |
| YY526 | JKM139 | atg32::kanMX | this study |
| YY363 | JKM139 | nuc1::klTRP1 | (*2*) |
| JL218 | JKM139 | aft1::kanMX | (*3*) |
| YY652 | JKM139 | atg1::kanMX | this study |
| LS048 | JKM139 | ymr1::kanMX | this study |
| LS047 | JKM139 | atg15::kanMX | this study |
| YY571 | JKM139 | dnm1::kanMX | (*3*) |
| JL332 | JKM139 | ppg1::kanMX | this study |
| YY688 | JKM139 | atg32::kanMX nuc1::klTRP1 | this study |
| JL351 | JKM139 | atg44::kanMX | this study |
| JL384 | JKM139 | prb1::kanMX pep4::hphMX | this study |
| **Strains for fluorescence microscopy analysis of mitophagy** | | | |
| JL336 | BY4741 | MATa ura3Δ his3Δ1 leu2Δ met15Δ IDH1-GFP-hisMX | (*4*) |
| JL344 | JL336 | nuc1::kanMX | this study |
| JL347 | JL336 | atg32::kanMX | this study |
| JL383 | JL336 | ymr1::kanMX | this study |
| JL377 | JL336 | atg15::kanMX | this study |
| JL338 | JL336 | aft1::kanMX | this study |

**Table S2**. List of DNA oligos used in this study

| Name | Sequence (5’ to 3’) | Comments |
|---|---|---|
| **A.** Primers for amplification of the *MAT***a** locus for *Break-Ins* sequencing | | |
| mata-xxx-F1 | TCGTCGGCAGCGTCAGATGTGTATAAGAGACAGxxxGCATAGTCGGGTTTTTCTTTTAGTTTCAGC | To amplify the *MAT***a** locus for Break-In sequencing. 11/18 bp from HO cut site. xxx represents home index. |
| mata-xxx-R1 | GTCTCGTGGGCTCGGAGATGTGTATAAGAGACAGxxxCAACCACTCTACAAAACCAAAACCAGGGT | |
| **B.** Primers for amplification of DNA probes used for Southern blot | | |
| mtDNA F1 | CACCACTAATTGAAAACCTGTCTG | To amplify mtDNA specific DNA probe |
| mtDNA R2 | AACCGTACGTGCGACTTTCATC | |

1. J. K. Moore, J. E. Haber, Cell cycle and genetic requirements of two pathways of nonhomologous end-joining repair of double-strand breaks in Saccharomyces cerevisiae. *Mol Cell Biol* **16**, 2164–2173 (1996).
2. Y. Yu, X. Wang, J. Fox, R. Yu, P. Thakre, B. McCauley, N. Nikoloutsos, Y. Yu, Q. Li, P. J. Hastings, W. Dang, K. Chen, G. Ira, Yeast EndoG prevents genome instability by degrading extranuclear DNA species. *Nature communications* **15**, 7653 (2024).
3. J. Fox, Y. Yu, Y. Yu, P. Thakre, C. Fox, Q. Li, Y. Wang, A. Hughes, X. Wang, K. Chen, G. Ira, Deficits in mitochondrial dynamics and iron balance result in templated insertions. *Nature communications* **16**, 5454 (2025).
4. W. K. Huh, J. V. Falvo, L. C. Gerke, A. S. Carroll, R. W. Howson, J. S. Weissman, E. K. O'Shea, Global analysis of protein localization in budding yeast. *Nature* **425**, 686–691 (2003).
